# Cilia-mediated transport across scales in the mammalian brain: from basal bodies to cell geometry to streams

**DOI:** 10.64898/2026.11.30.770375

**Authors:** Shoba Kapoor, Christian Westendorf, Stefano Villa, Yong Wang, Gregor Eichele, Eberhard Bodenschatz

## Abstract

The flow of cerebrospinal fluid (CSF) in the mammalian brain is driven by the coordinated beating of motile cilia on multiciliated ependymal cells lining the ventricular walls. In the two lateral ventricles of mice, ciliary beating direction correlates with translational and rotational polarity. Do similar correlations exist in the multidirectional flows above the walls of the ventral third ventricle (v3V)? Do the ciliary beating directions at the cell level point in the direction of the near wall flow? How do these directions agree with translational polarity for all 40,000+ cells lining the v3V and with rotational polarity down to the direction of each cilium? Are the observations conserved across animals of equal age? Here we present high-resolution measurements of near-wall flows at the v3V walls of murine brains and quantify the translational and rotational polarity of all ependymal cells. We find: (1) the complex flow patterns observed at the walls of the v3V in vitro are highly conserved across animals of same age, indicating a precise and robust functional organization; (2) the translational and rotational polarity of the ependymal cells, along with their apical morphology, correlate with the measured near wall flows with little variation among animals in most regions of the v3V. However, in one specific region of the v3V translational polarity does not align with the flow, while rotational polarity does. We also find that the apical area of ependymal cells and their cilia bundles, respectively, form a second, independently conserved pattern that does not align with the flow modules, and that the major axis of the cilia bundle predicts the axis of translational polarity. Together, these findings point to a tightly regulated mechanism underlying CSF flow in the v3V, with implications for understanding CSF transport and homeostasis in the brain.

## Introduction

Cerebrospinal fluid (CSF) circulates throughout the brain and spinal cord, helping to safeguard and sustain the central nervous system [1]. CSF is primarily produced by the choroid plexus located at the blood-brain barrier [2]. It flows through an interconnected network of four cerebral ventricles, which include the two lateral ventricles, the third ventricle, and the fourth ventricle. In humans, the total volume of CSF ranges between 130 and 150 milliliters, with a complete turnover occurring approximately four times daily [3–5].

The walls of the cerebral ventricles are lined with specialized epithelial cells called ependymal cells. Most of these cells are equipped with bundles of motile cilia on their apical surfaces, which generate directional CSF flow near the ventricular walls. This flow distributes nutrients, removes waste, and maintains brain homeostasis [1,2,6]; it also may have other brain signaling functions [7]. The ventricular system has been proposed as a potential avenue for drug delivery, circumventing the blood-brain barrier’s limitations [5,8,9]. By elucidating the precise mechanisms of CSF directional transport within the brain’s ventricles, targeted drug or nutrient delivery could be facilitated, offering therapeutic benefits to patients afflicted with neurological disorders.

Among the four ventricles of the brain, the third ventricle is located between the hemispheres and is divided in a dorsal and a ventral part. The ventral part also known as the hypothalamic ventricle or the ventral third ventricle (v3V), has a multidirectional flow pattern, with speeds ranging from 150 to 500 µm/s [10]. The ventricular-ventricular wall distance in the v3V is 100 microns or less, which, combined with the flow speeds, results in a Reynolds number that is much smaller than 1 [11]. Therefore, the flow is laminar and, near the walls, generated locally by the cilia bundles. The narrow inflow and outflow ducts of the v3V result in the dominance of this steady, cilia-driven near-wall flow over the pulsatile flow driven by the vascular system [12].

Studies of the lateral ventricle have demonstrated that the directional beating of ependymal cilia is governed by the asymmetric localization of core planar cell polarity proteins. These proteins establish both the polarity of individual cells and the polarization of the tissue [13–15]. It has been theorized that during development, the ependymal progenitors, radial glial cells, respond to pre-existing fluid flow signals that polarize the cells and align the tissue’s overall polarity [16–18]. In vitro experiments have demonstrated the cilia beating direction to align with externally imposed flows [19]. Two specific types of cell polarity were described in the literature: translational polarity (TP), which refers to the asymmetric positioning of cilia bundles on the cell’s apical surface, and rotational polarity (RP), which describes the orientation of the basal foot of an individual cilium within a cilia bundle of an ependymal cell [17,20–22]. In the lateral ventricle, these polarities align with posterior-to-anterior CSF streams observed near the ventricular walls. These streams are straight and devoid of any complexity. In contrast, the v3V exhibits complex and intertwined flows and ciliary beating directions [10]. While the CSF flow entering and exiting the v3V determines the flux through it, it fails to explain the complex network of streams. To address this, a quantitative comparison of flow patterns and ependymal polarizations in the v3V is essential. Ideally, this comparison should be made at the cellular level, or even at the level of each cilium, for a statistically significant number of brains at a comparable level of animal development.

Here we quantify for v3V explants of many mice, the cell-localized, cilia-driven flow and the translational and rotational polarities, as well as the cell morphology, of each of the more than 40,000 ependymal cells lining a wall of the v3V. In selected regions, this includes the orientation of each basal foot within the cilia bundles. The flow on the hemispheres, as measured in in vitro preparations, is highly correlated with cell morphology, translational polarity, and rotational polarity on the cellular and even ciliary scale almost everywhere. While rotational polarity aligns with the local flow in all regions examined, translational polarity does not. The high degree of consistency observed in cell polarity, cilia orientation and cellular structure support the hypothesis that ventricular polarization and CSF flow are governed by highly organized genetic and developmental programs.

## Results

### Cilia beating forms complex v3V streams

CSF enters the v3V through the tubular inflow and exits through the tubular outflow. To understand the role of cilia beating for the complex flows observed, first a numerical simulation of a solely pressure-driven CSF flow from in- to outflow without cilia was performed. Micro-CT scans provided the geometry (Fig 1A, [23]). The flow of CSF was simulated employing the lattice Boltzmann method, incorporating a physiological inflow velocity and incompressibility of the CSF. Non-slip boundary conditions were applied to the v3V walls, while a pressure boundary condition was given for the outflow. Notably, a laminar and predominantly straight flow pattern was observed throughout the entire ventricle as shown in Fig 1B. It is strikingly different from the complex near-wall flow observed on v3V explants [10] (also shown in Fig 1C). This implies that the flow cannot be attributed to an external source, and the cilia’s directionally rhythmic beating is the source of the complex flow geometry.

**Fig 1.**
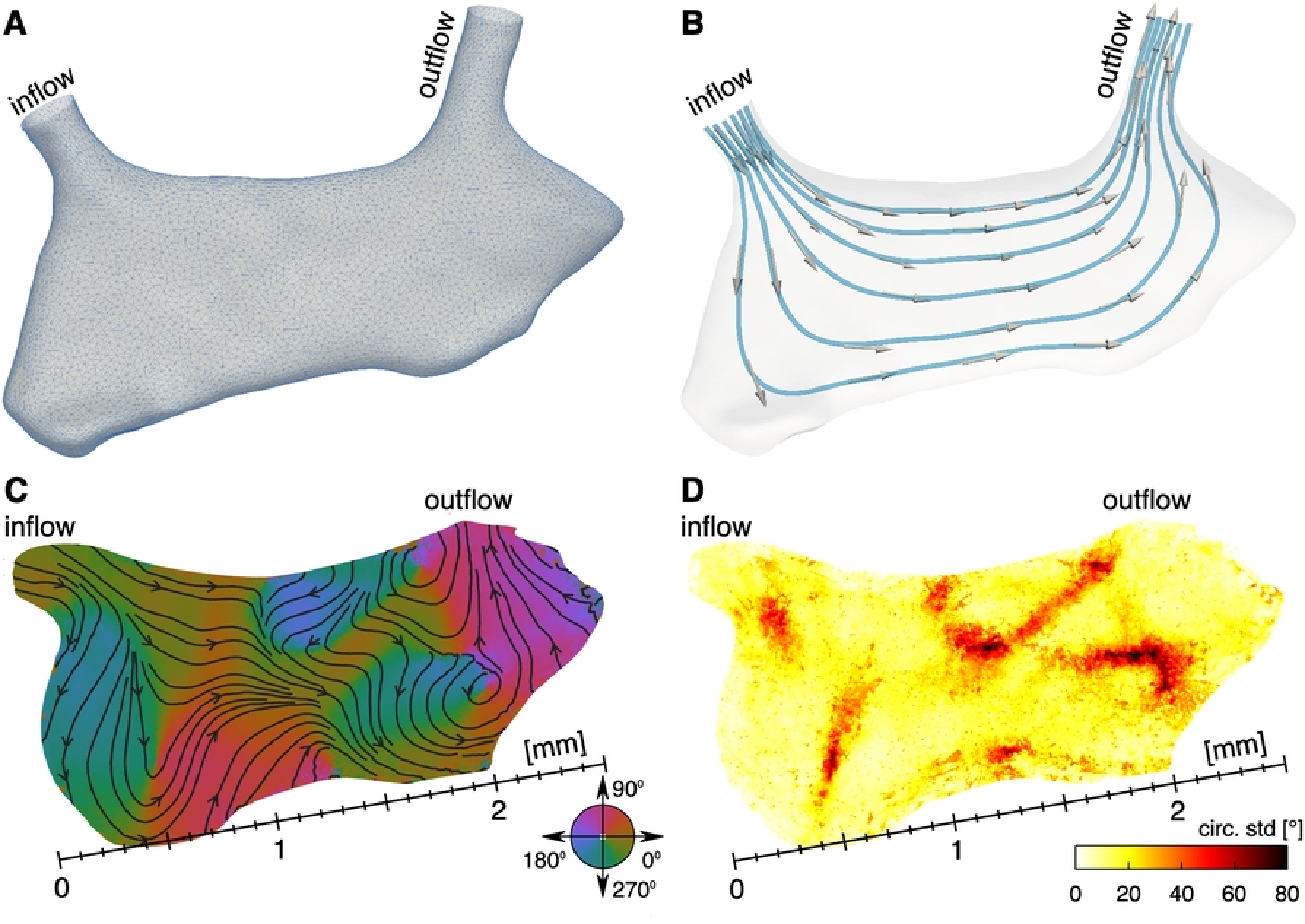
Cilia induced flow patterns within the v3V. (**A**) Geometry of the v3V reconstructed from micro-CT scan data [23]. (**B**) Computational fluid dynamics simulation of the flow (streamlines, blue) through the v3V geometry if no cilia would be present. (**C**) Actual recorded flow map of the v3V averaged over 35 individual flow maps on a regular grid. Color code gives the direction of the flow with streamlines (black) superimposed on top. (**D**) Circular standard deviation computed for each grid point of the averaged flow map. Scale in (C,D) indicates Bregma levels.

To assess the conservation of the complex cilia-driven flows between animals of comparable age, an observer-independent methodology was used. This involved analyzing the flow patterns from multiple animals, scaling to size and overlapping, followed by the averaging of multiple recorded flow maps. To this end, the near-wall flows were measured by tracking 1 µm fluorescent tracer beads across the left hemisphere of 35 mice requiring 3-6 individual recordings per animal. The resulting flow maps were then registered to each other by rescaling, which is necessary because the shape and size of the v3V vary slightly from mouse to mouse and as an unavoidable consequence of the preparation process. Finally, the average value along grid points represents the average near-wall flow of CSF along the ventricular walls of the 35 mice, as depicted in Fig 1C. The circular standard deviation, which serves as a measure of variation between samples, remains within the range of 30° for large portions of the ventricular surface (Fig 1D, from white to yellow). The regions exhibiting strong variation (Fig 1D, orange to red) are associated with flow junctions and vortices, which are highly sensitive to the overlapping and registration procedures employed.

### Rotational polarity and stream directions correlate

The rotational polarity (RP) of an individual cilium within a bundle is defined by the polarized position of the basal foot, which protrudes from the basal body and points in the direction in which that cilium beats [21,22]. This coupling between the position of the basal foot and the beat direction of the cilium is fixed during the rotational polarization of the basal bodies; when it fails, ependymal cilia beat directionally only at the level of the individual cell and no longer across the epithelium [24]. To this end, the hemispheres of 3 mice were fixed after recording their individual v3V flow maps in vitro. After fixation, the basal bodies were stained for Odf2 and the basal foot for Centriolin. The markers were then fluorescently imaged with a confocal laser scanning microscope equipped with a 63x oil immersion objective, over a region of interest of size ∼100,000–120,000 µm^2^. The RP-vector was then assigned to each cilium (Fig 2A, yellow vectors) via automated image analysis within each of the cilia-bundles measured (see Materials and methods). The individual RP-vectors were then averaged over a bundle (typically 30-60 cilia) to obtain the entire bundle’s rotational polarity RP^bd^ (black arrow in Fig 2A). This resulted in a vector field (Fig 2B) that by image registration was compared to the previously recorded flow at the bundle’s location. Registration was achieved by visually matching the RP^bd^ vector field to the flow map of the same v3V. The alignment between the flow and the RP^bd^ was then examined and three exemplary streams are depicted in Fig 2C (streams 3 and 4 and the separatrix region dividing those two streams). Within the circular regions of interest (ROIs) (black circles, radius = 100 µm) all recorded tracks of fluorescent tracers (Fig 2C) and the rotational polarities of all cells therein (Fig 2D) were then compared by their circular average and standard deviation. The RP^bd^ was observed to be aligned with the flow directions in both analyzed regions (Fig 2E, different colors reflect different animals). This holds true even though stream 4 is oriented directly against the simulated pressure driven flow (Fig 1B). We found inter-animal variability in RP^bd^ to be minimal, with differences of up to ∼21° (S1 and S2 Tables). These findings demonstrate a strong correlation between stream orientation and rotational polarity.

**Fig 2.**
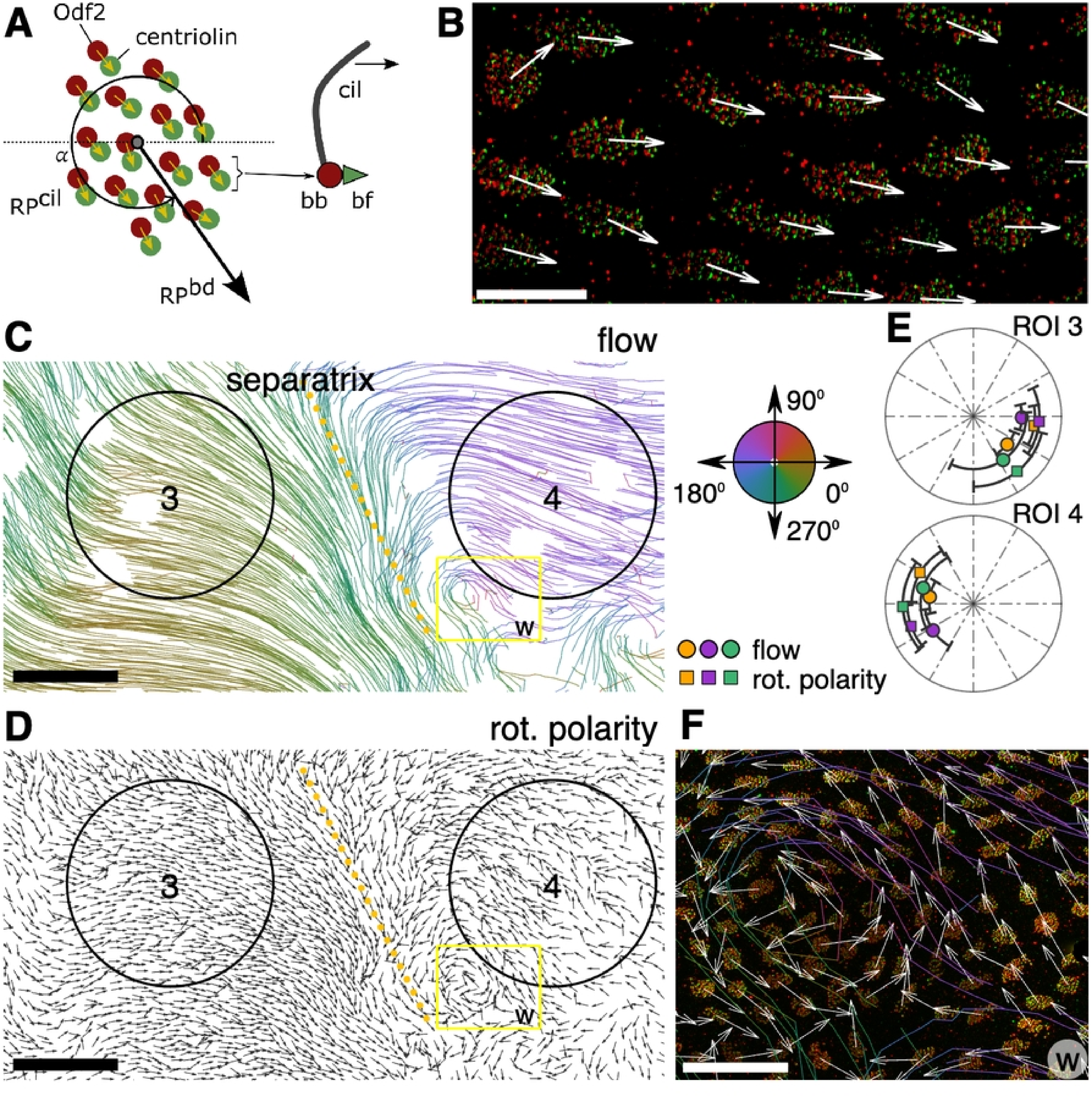
Near-wall flow and rotational polarity close to the separatrix region of the v3V. (**A**) Apical view of a cilia bundle. Basal bodies (Odf2 in red) and basal feet (Centriolin in green) are drawn. The individual rotational polarity (yellow arrow, RP^cil^) of an individual cilium is given by the alignment of the basal body (bb) and the basal foot (bf). The bundle’s rotational polarity (RP^bd^, black arrow originating at the bundle centroid) is the circular average of all RP^cil^ within that bundle. (**B**) shows a typical maximum intensity projection of a recorded confocal z stack with the white arrows marking the resulting RP^bd^ vectors. Basal bodies are stained in red and basal feet in green. (**C**) Flow map of the separatrix region color-coded for direction and (**D**) RP^bd^ map (black arrows) of the same specimen in the exact same region. (**E**) Quantitative comparison of the flow direction (circles) and RP^bd^ (squares) within the two opposing streams 3 and 4 forming the separatrix. Same colored markers indicate the corresponding flow map and RP^bd^ of the same animal (further evaluated in S1 and S2 Tables). The respective evaluated regions are marked by black circles in (C) and (D). (**F**) Counterclockwise whirl-like alignment of cilia bundles, their RP^bd^ (white arrows) and the resulting flow on top (color-coded for direction). The whirl’s location is marked by the yellow rectangle in (C,D). Note, that RP^bd^ arrows (D,F) are mostly tangential to the flow lines despite the dramatic changes in stream directions. Scale bars: (B) 10 µm, (C,D) 100 µm, (F) 25 µm.

Next to the various streams, the v3V exhibits smaller, but yet very recognizable flow patterns. A prominent example is the counterclockwise vortex, located close to the separatrix (Fig 2C and 2D, yellow rectangle). When compared, the flow map aligns with the vector field of rotational polarity, extending down to the individual cell level. This alignment results in a flow structure that is confined to a few cells in size (Fig 2F).

### Translational polarity and streams across the v3V

Polarization of multiciliated ependyma can also be observed through translational polarity (TP). TP is defined as a vector originating from the cell’s centroid and extending to the centroid of the basal body patch, which was immunostained for γ-tubulin (as shown in Fig 3A). Analogous to the rotational polarity analysis, an automated image analysis algorithm segmented the recorded fluorescence image and determined the TP for each cell. This resulted in a vector field (Fig 3B), which again could be quantitatively compared to the cilia driven flow. We measured both flow and TP maps for multiple animals and an exemplary flow map with its corresponding TP map is shown in Figs 3C and 3D, respectively. As for RP, circular regions of interest (r = 100 µm) were positioned at the stream centers of each recorded flow and TP map using consistent anatomical landmarks, such as stream shapes, v3V boundaries, inflows, outflows, and the Bregma axis. Fig 3E presents clock face plots illustrating the average flow direction and TP within each region of interest. Across three animals, TP exhibited greater variability within a specific evaluated region of interest compared to the corresponding flow direction. TP fluctuated between 30 and 60° around the computed average, whereas stream directions demonstrated a variability of less than 30°. This can be partially attributed to the definition of translational polarity, as the computed direction requires a clear offset between the centroids of the cell and the cilia bundle patch. Considering these limitations, we compared the overall average translational polarity (n=18 animals, blue arrows) and stream directions (n=21 animals, yellow arrows) for each stream. We observed a consistent clockwise shift, which ranged from 8 to 34° depending on the specific regions of interest. However, there was a notable exception in stream 6B, where the difference was close to 90° (Fig 3E and S3 Table).

**Fig 3.**
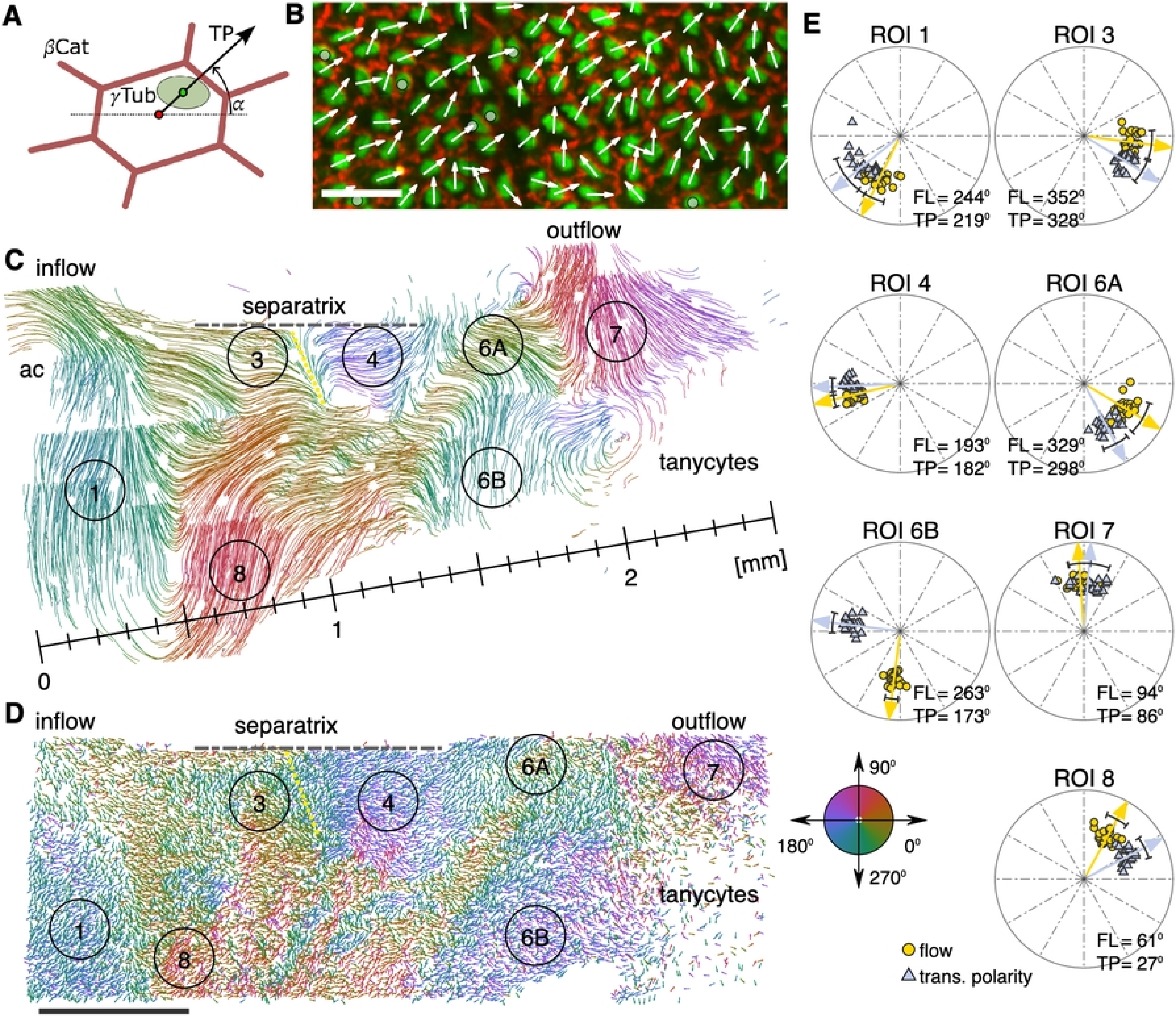
Comparison of stream direction and translational polarity across the entire v3V. (**A**) Apical view of an ependymal cell. The vector from the cell centroid to the basal body and its angle (α) define the translational polarity (TP) of that cell. The angle is given with respect to the horizontal reference (dotted line). This reference is parallel to the roof of the v3V shown in (C) and (D) as a dashed gray line. (**B**) Section of an explant immunostained for the cell wall (β-catenin in red) and basal body (γ-tubulin in green) with the white arrows representing the computed TP. (**C**) Flow map obtained from bead tracking over the v3V wall and (**D**) TP map of the v3V wall of that same specimen. Both are color-coded for their individual directions. Circles represent regions for which flow direction and TP were compared. The separatrix is additionally highlighted by a yellow dotted line. (**E**) Quantitative comparison of the flow direction (n=21, yellow) and the translational polarity (n=18, light blue) within the ROIs defined in (C) and (D). Error bars show the respective circular standard deviations. Scale bars: (B) 100 µm, (D) 500 µm.

This discrepancy necessitated a more in-depth examination of the rotational polarity in this region, as RP serves as the direct measurement of ciliary polarity. After recording the flow map (Fig 4A), we stained and imaged a subsection around stream 6B of that specific tissue. Upon direct visual comparison, we observed that the stream and RP directions are well aligned in this region (Fig 4B). The respective averages within the region of interest are oriented towards 270° (Fig 4C), and they differ within the same margin as reported for streams 3 and 4 (Fig 2E). The reason behind the discrepancy between the flow direction and translational polarity in stream 6B remains unclear.

**Fig 4.**
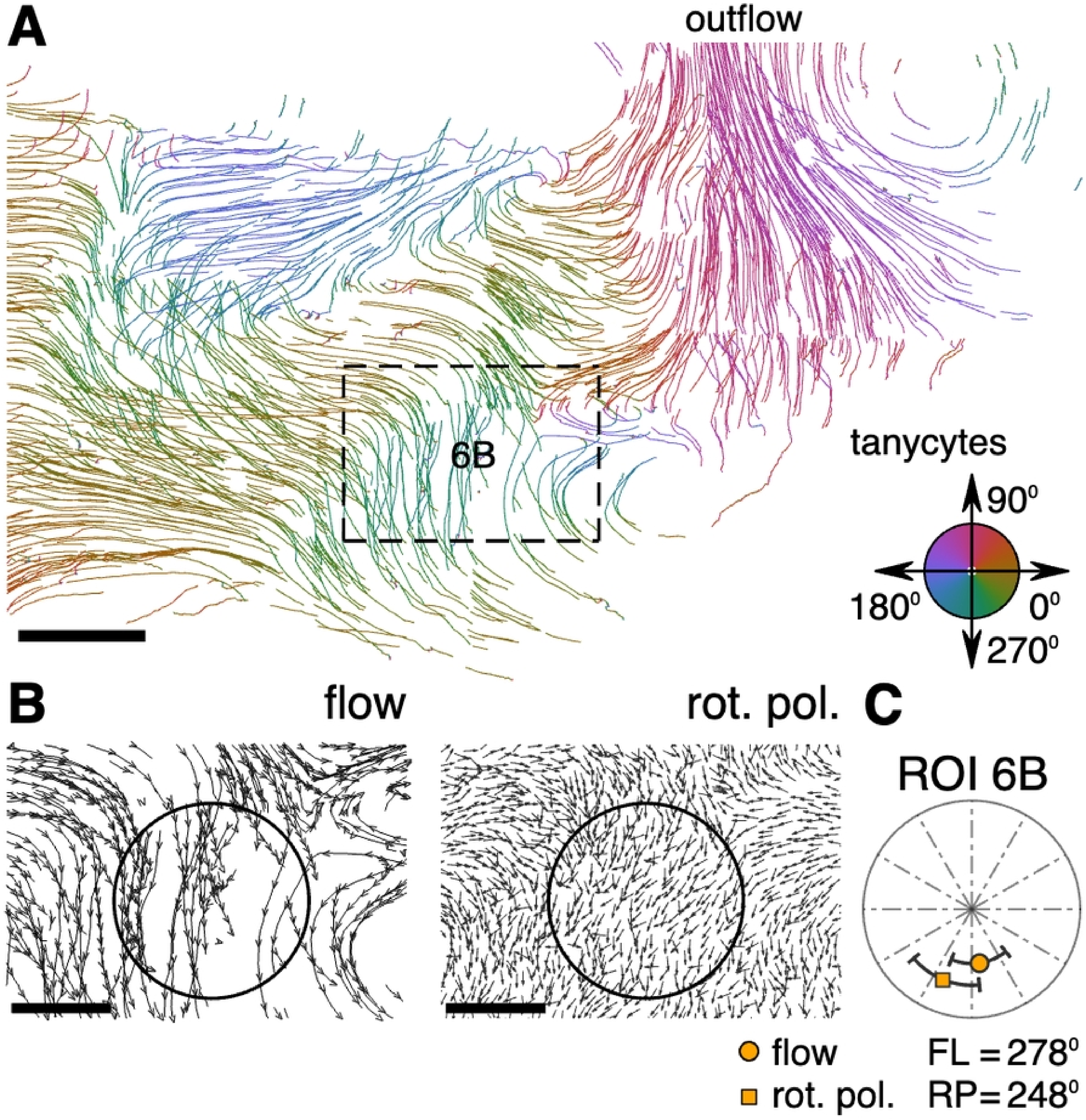
Collinearity of stream 6B and underlying rotational polarity in the v3V. (**A**) Posterior section of an exemplary flow map for which the rotational polarity was recorded at the approximate location of stream 6B (highlighted by the black dashed rectangle). Color code shows the direction of the flow. (**B**) Side by side comparison of the flow (left) and the rotational polarity (right) within the highlighted region. (**C**) Average stream (circle) and rotational polarity direction (square) show that within stream 6B both are oriented towards 270 degrees. Scale bars: (A) 200 µm, (B) 100 µm.

Finally, we conclude that, except for stream 6B, the flow directions and TP are aligned throughout the ventricular wall. This alignment cannot be attributed to the flow directions of purely pressure-driven flow without cilia action (Fig 1B). In other words, the pressure-driven flow is not the primary factor influencing cilia orientation and cell polarity.

### Conservation of apical area geometry in the v3V

β-catenin and γ-tubulin double staining was used to characterize the v3V ependyma (Fig 5A, B). In particular double staining revealed the size of the apical area of ependymocytes (A_ce_) and the area and shape of cilia bundles (A_bu_). We used segmented images from the TP analysis in Fig 3 to determine the apical area sizes of ependymal cells and the area covered by cilia on each cell (Fig 5A). Fig 5B shows the β-catenin and γ-tubulin staining showing apical surfaces of cells and the area covered by cilia bundles of different sizes. The histogram of Fig 5C shows a strong correlation between the apical areas of ependymocytes and of cilia bundles. Across the v3V cell and bundle areas vary by a factor of two. Are small and large features randomly distributed across the v3V or do they exhibit a discernible pattern? Fig 5D and 5E depict maps that illustrate the distribution of cell and bundle areas within the v3V. These areas are represented by colored dots, with large cells and bundles depicted in red and small cells and bundles in blue. Notably, large cells and bundles are enriched in three specific regions, as indicated by the black arrows. S1 Fig gives size maps of four mice. The red dotted size domains extend dorsoventrally and are roughly the same size as the flow domains. However, the pattern’s subdivision is not correlated with the flow or polarity maps (Figs 1–4). Larger-than-average cells are located in the inflow region and posterior to the separatrix. Two notable thin strands of larger cells descend from the inflow region to the floor of the v3V (Fig 5D, three black arrows). Although these strands are only a few cells in width, they are apparent in all 18 analyzed v3Vs. In fact, the sizes of cells and cilia bundles in different v3Vs give a nearly identical global pattern (S1 Fig). The significance of the pattern of the cell and bundle size is unknown, but large ependymocytes may be more efficient in transependymal transport of molecules.

**Fig 5.**
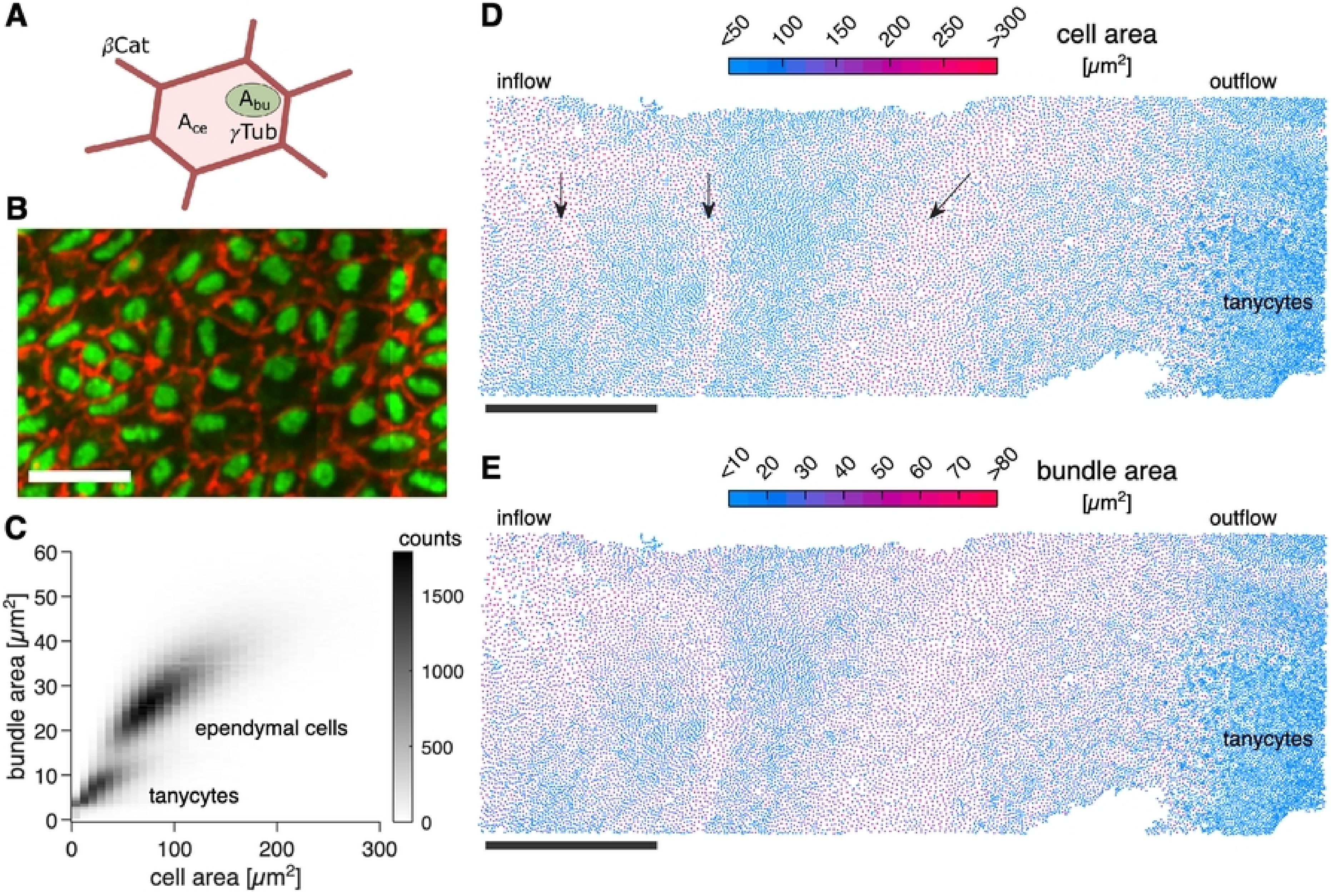
Conservation of v3V apical area pattern. (**A**) Apical view of an ependymal cell with apical area of the cell (A_ce_) in red and the area of the bundle (A_bu_) in green. (**B**) β-catenin and γ-tubulin staining of the ependyma. (**C**) Histogram of all cell vs. bundle areas for 18 mice (>370,000 cells). The patch of smaller cells consists predominantly of monociliated tanycytes whose cellular architecture differs from that of ependymocytes. (**D, E**) A_ce_ (D) and A_bu_ (E), calculated for the same specimen as shown in Fig 3B. Note the conserved dorsoventral domains of larger cells and bundles are marked with black arrows. Scale bars: B 25 µm, D, E 500 µm.

### A new methodological approach for translational polarity

Because apical area alone cannot indicate the direction of ciliary beating, we next asked whether a different geometric feature, such as the shape of the cilia bundle, could serve as a faster, single-stain readout of cell polarity (Fig 6). Traditionally, TP is determined by connecting the centroids of the cell and bundle apical areas, which requires immunostaining of the cell membrane and the basal bodies.

**Fig 6.**
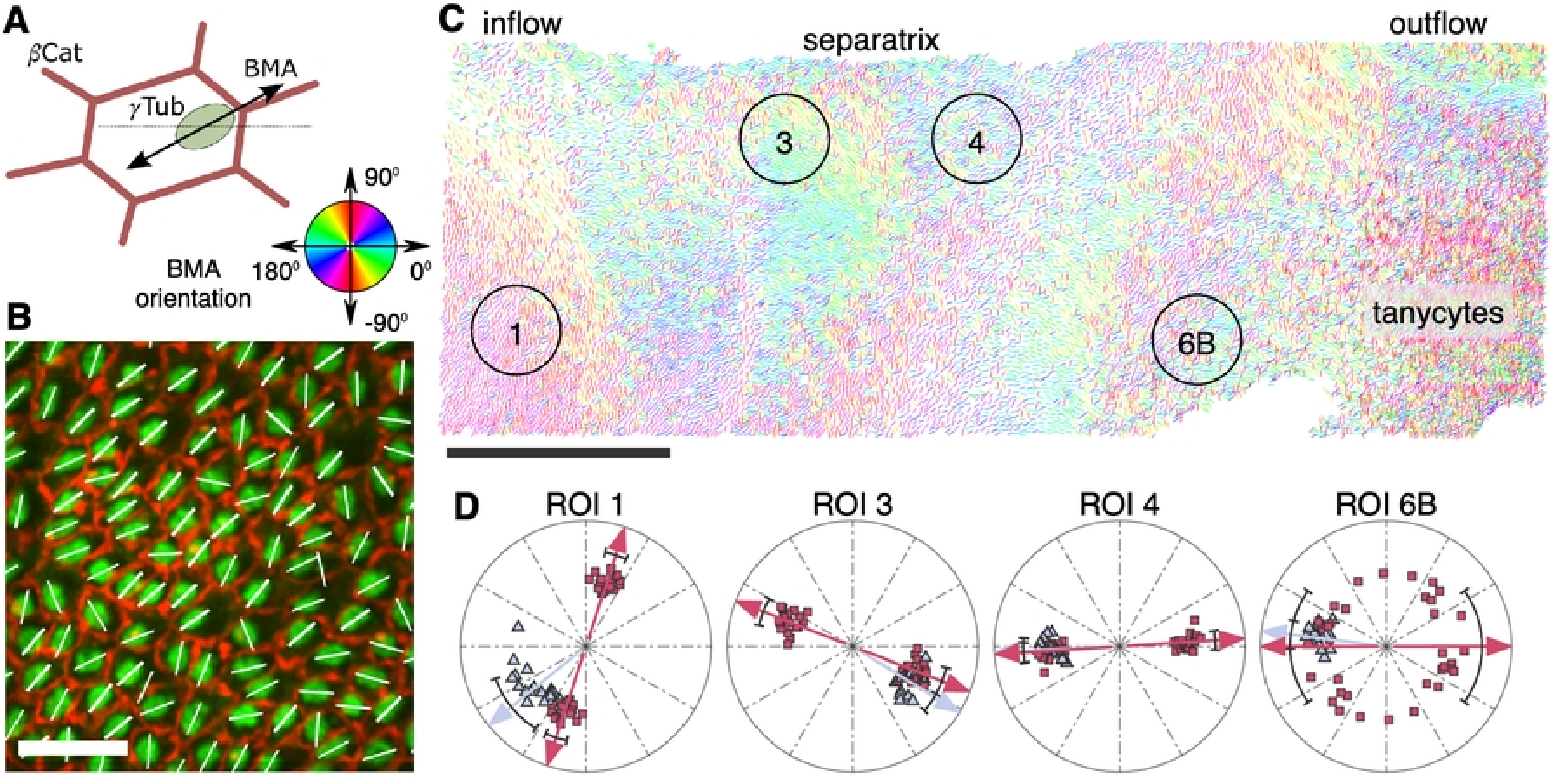
The major axis of the cilia bundle approximates TP. (**A**) Apical view of an ependymal cell. The bidirectional major axis (BMA) of the ellipse shaped cilia bundle (γ tubulin, green) is a bidirectional value and given with respect to the horizontal reference (dotted line). (**B**) BMA assigned to a γ tubulin-stained ependymal tissue (white lines). (**C**) BMA across the ependyma of a single specimen. Color-coded lines represent the direction of each BMA. (**D**) Quantitative comparison of the translational polarity (light blue) and the BMA of n=18 v3V explants in the 4 selected regions of interest highlighted in (C). Each individual BMA is plotted twice to include its mirror value (+180°). Scale bars: B 25 µm, C 500 µm.

In most ependymal cells, the apical aspect of the cilia bundle resembles an ellipse, whose bidirectional major axis (BMA) is shown in Fig 6A and 6B. Fig 6C shows a map of the entire v3V (same sample as for Figs 3 and 5), plotted for BMA. Each color-coded line represents the major axis of one cilia bundle. The same overall pattern is found in all analyzed v3Vs (S2 Fig), indicating that the bundle major axis is conserved between animals.

Unlike TP, BMA is an axial quantity, as it defines the axis along which a bundle is elongated, but not in which of the two opposite directions the cell is polarized. The near-wall flow, recorded beforehand on the same explant, resolves this ambiguity. Thus, a single γ-tubulin stain provides the axis of translational polarity, while the near-wall flow determines its direction. Together, these measurements provide a directional readout of TP without the double staining of β-catenin and γ-tubulin.

We compared four regions of the BMA map with its respective TP map quantitatively and found that BMA and TP correlate (Fig 6D, n = 18). The bundles in stream 1 are highly aligned in a direction that is slightly offset from the TP. The bundles in streams 3 and 4 align very well with the TP, which highlights the precise formation of the separatrix region and its opposing flows. While the circular average of all bundle major axes in ROI6B matches the TP, the distribution of individual samples in this region is almost arbitrary. This deviation may be attributed to the fact that ROI6B consists of a mixed population of small and large multiciliated ependymal cells, as well as mono-/biciliated tanycytes.

## Discussion

### Modular organization in polarity and cell sizes

The fluid flow in the v3V as it would occur in the absence of cilia would lead to a flow map which is simple, extending between the inflow and outflow with straight flows that would essentially follow the shape of the v3V (Fig 1B). In reality, the flow pattern consists of interlaced modules of streams, each characterized by a preferred direction (Fig 1C). We show here that despite its complexity, this modular organization varies little between mice. Regions of high variation between the modules are relatively narrow (Fig 1D), indicating that the boundaries between the modules vary only slightly in position. We established a large-scale quantification procedure to determine TP and RP and their local and global correlation with the streams. We found that the modular organization of streams correlates with TP and RP (Figs 2–4). Such correlation was also reported in the pioneering studies of the ependyma of the lateral ventricles [20,22].

It has not escaped our attention that the apical areas of ependymal cells vary. Small and large cells are not randomly distributed throughout the v3V wall but display a highly conserved pattern (Fig 5). Cells with a large apical area also display large cilia bundles (Fig 5C). Reminiscent of the modular organization of streams, the distribution of large and small cells and large and small bundles is modular (Fig 5D and 5E; S1 Fig). Two modules of large cells and cilia bundles are found rostrally and one extends in the center of the v3V (Fig 5D, black arrows; 5E). Although the stream modules and the apical area modules overlap, they are of very different shapes.

We envisage two types of transport mechanisms: The first is within the ependymal plane, driven by polarized CSF streams. The second type of transport is trans-ependymal. We propose that large cells are more efficient in the transport across the ependyma than small cells. Solute carriers are abundantly expressed throughout the ependymal lining [25] and could mediate transependymal solute exchange.

In the v3V, stream 6B is directed towards the tanycytes (Figs 1C, 3C and 4A), which are cells that project a single sensory cilium into the ventricle and hence do not contribute to the in-plane transport of CSF (Figs 3C and 4A). Our data show that flow velocity reaching the tanycytes is strongly diminished (Figs 3C and 4A) but measurable in explants. Such a reduction in velocity may allow solutes to interact with potential ligands. Tanycytes extend long basal processes to blood vessels and to neurons of the hypothalamus [26], have metabolic, neuroendocrine and neurogenic functions [27], and move signaling ligands in both directions across the ventricular wall. Previous studies show that tanycytes internalize CSF-borne ghrelin [28]. This could be mediated by stream 6B. Tanycytes also take up blood-borne leptin and release it into the CSF through an ERK-gated route [29]. Leptin released in this way would enter stream 7 and flow through the aqueduct into the fourth ventricle.

In mice, loss of core planar cell polarity components such as Celsr2 and Celsr3 [13], the Dishevelled proteins [15], or Daple [22] disrupts ciliary orientation in the lateral ventricles and causes hydrocephalus. In humans, bi-allelic mutations in CCDC88C, the gene encoding DAPLE, cause autosomal-recessive non-syndromic congenital hydrocephalus [30]. Neuropathological examination of affected fetuses shows a disrupted ependymal lining consistent with a planar polarity defect [31]. In all of these cases, polarity is lost. The current understanding of how genetic mutations impact the modular organization and solute transport within the v3V remains limited.

### Stream and TP discrepancy in stream 6B

For stream 6B, flow direction and TP diverge (Fig 3C-E). This region is adjacent to the tanycytes and consists of a heterogeneous population of multiciliated ependymal cells and uni- and biciliated tanycytes, which may contribute to the observed discrepancies [26]. Notably, RP is well aligned with the stream direction within this region, suggesting that rotational polarity remains a more reliable predictor of stream direction than TP in mixed cell populations (Fig 4B, C). These results highlight the need for refined analytical approaches to assess ciliary polarity in regions of cellular heterogeneity, where standard TP analyses may be insufficient.

### Bundle major axis and TP

The major axis of the ellipse shaped maximum intensity projection of the cilia bundle (Fig 6A-C) approximates TP (Fig 6D). The cilia bundle has been described before in wild-type and mutant mice, but only at the level of small groups of cells and in the lateral ventricles [14,20]. We have extended our quantitative analysis capable of including several modules of the v3Vs of 18 animals (Fig 6D). This analysis revealed that the major axis of the cilia bundles is conserved between animals and can indeed be used as a proxy for translational polarity (S2 Fig). For this analysis, a single staining of γ-tubulin is sufficient.

## Materials and methods

### Animals

C57BL/6N male mice of 8-12 weeks of age were sacrificed by cervical dislocation and explants of v3V were isolated by microdissection [10]. All experiments were performed according to the German Law on Animal Welfare and were authorized by the Office for Consumer Protection and Food Safety of the State of Lower Saxony (33.19-42502-04-17/2490).

### Flow map recording

The v3V explant was immersed in a medium containing 1 µm sized fluorescent tracer particles and kept at room temperature throughout the experiment. The beating cilia on the explants upside drove the fluid flow, which was then video recorded as described previously [10]. To document the flows across the entire ventricular wall, three partly overlapping and adjacent regions (∼1.3 x 1.3 mm) were recorded (frame rate = 29 Hz). At each position, multiple videos were captured at slightly changed z positions. Each video was subject to particle tracking analysis as previously described [10] resulting in a 2-dimensional flow profile per video. These particle tracks were then color-coded for flow direction using a perceptually uniform color map [32], implemented into MATLAB by the phasemap.m function [33]. Finally, the collections of particle tracks of different (x,y,z) positions were manually stitched using a custom-made graphical user interface (GUI) in MATLAB. A small number of fluorescent particles had irreversibly attached to the ventricular wall and in addition to the computed tracks could be used as fiducials to improve alignment of the square images.

### Flow map analysis

The stitched flow maps were individually rotated (to correct for possible differences during recording), such that an imaginary line connecting inlet and outlet became horizontal. This line (Fig 3C, gray dashed line) defines the roof of the v3V and all flow directions are computed relative to this line. Bregma coordinates could be deduced from the location of the anterior commissure (Fig 3C, ac). Finally, the locations of the streams were identified on the particular flow map by (1) their characteristic average direction and (2) their distance to the anterior commissure, following the approach established by Faubel et al. [10]. Once identified, the circular average and standard deviation were calculated from all track directions within a circular region (r = 100 µm) around the identified center of the particular stream. Circular statistics were calculated in MATLAB using the circ_mean.m and circ_std.m functions of the circular statistics toolbox [34,35].

### Flow map averaging

To compare flow directions across different explants, each flow map was first interpolated on a grid (20 µm grid step size). Then, overlapping of two flow maps i and j used a minimization process (S1 Text) warping the flow map j to optimize its superposition to flow map i. This required an affine transformation of the map consisting of a rotation in plane plus two translations and dilatations along the two in-plane axes. After an optimized overlap is found, local differences in the directions are quantified by the parameter Δθ_i,j_(*X*) = θ_i_(*X*) − θ_j_(*X*) where angle θ_m_ is the flow direction of a generic sample m evaluated at position *X*. Comparison involving more than two flow maps required repeating the described procedure for different samples and subsequently overlapping the resulting transformed flow maps. Finally, average flow direction and its circular standard deviation was obtained by a pointwise circular average.

### Computational fluid dynamics

Computational fluid dynamics was implemented to visualize the CSF flow through the v3V in the absence of cilia. The simulated geometry was reconstructed from a micro-CT scan [23] of which only the v3V part was considered. The simulation was performed using Palabos [36], an open source library based on the lattice Boltzmann method. The CSF was assumed to be incompressible, with the same viscosity and density as water. The flow rate at the inlet was set based on a physiologically reasonable mean velocity of 250 µm/s [37], and an outlet pressure was given as a reference. All walls were set to non-slip boundary condition. Finally, flow trajectories were generated in ParaView [38] based on the numerically obtained flow field. For such a low Reynolds number steady flow, the flow trajectories are the same as the streamlines.

### Immunohistochemistry

The bottom of a four-well plate dish (Thermo Fisher, Nunc, Article number 144444) was coated with a 5 mm thick layer of 2 % agarose (Biozym LE Agarose, Article number 840004) made with PBS. Explants previously used for flow map construction (see above) were transferred into the wells with their cilia side up. Tissue was held in place with an insect pin passing through adherent thalamus tissue. The tissue was fixed in methanol for 10 min at -20 °C. Methanol was removed, samples were rinsed twice with PBS, blocking solution was added (10 % goat serum in PBST [PBS; 0.2 % Triton X]) and incubated for one hour at room temperature. The primary antibody (Table 1) was diluted in 300 µl blocking solution and was incubated overnight at 4 °C. Subsequently, the whole mount was rinsed once and washed 4 times for 4 min in PBST. The secondary antibody (Table 1) diluted in blocking solution, was added and incubated overnight at 4 °C. After another rinse/washing cycle as described above, the tissue was mounted on the previously prepared slide (see below) in mounting medium (Vectashield, H1500). The round coverslip (Thermo Scientific, 12 mm #1.5) was gently pressed on the tissue and glued on with nail polish. Slide preparation: A home-made, silicon ring (RUBIX, 22 mm diameter, 8 mm aperture) with a thickness of 500 µm, was glued on a 35 mm diameter slide (Asylum Research).

**Table 1.** List of antibodies to immunostain v3V explants.

| **Antibody** | **Name and Dilution of stock** | **Company and Catalog Number** |
|---|---|---|
| primary | β-catenin 1:200 | #8480 (clone D10A8) Cell Signaling |
| primary | γ-tubulin 1:1000 | #T6557 Sigma |
| primary | Odf2 1:200 | #ab198189 Abcam |
| primary | Centriolin 1:1000 | #sc-365521 Santa Cruz Biotech. |
| secondary | Alexa488 anti mouse IgG1 1:400 | #A-21121 Invitrogen |
| secondary | Atto633 anti rabbit IgG 1:300 | #41176 Sigma |
| secondary | Alexa568 anti rabbit IgG 1:300 | #A-11036 Thermo Fisher |

### Translational polarity recording

The v3V walls stained for β-catenin and γ-tubulin were imaged using an Olympus IX83 microscope equipped with a Yokogawa CSU-X1 spinning disk unit and an Olympus PlanApo N 60x/1.45 oil objective. Fluorescence was excited with 488 nm and 633 nm diode lasers (60 mW and 150 mW, respectively; Phoxx series; Omicron) and emission of both lines were simultaneously captured by two Andor iXon Ultra cameras. The v3V was sequentially recorded with an individual overlap of 20 % between the different recordings. Each recording consisted of a z-stack reaching through the entire thickness of the stained ependyma.

### Translational polarity and cell geometry analysis

The maximum intensity projection of each recorded z-stack was stitched together using 2D cross-correlation in MATLAB. The resulting combined image was binarized using MATLAB’s internal functions as follows: First, the γ-tubulin fluorescence image was segmented by k-means clustering. As there is only one cilia bundle per cell, the resulting binarized γ-tubulin foreground then served as seeds for a marker controlled watershed transform of the β-catenin fluorescence image. For each identified cell the centroids of the γ-tubulin patch and the cell, given as the centroid of the β-catenin outline, were computed and the resulting vector between the two centroids gives the translational polarity (Fig 3A).

Equivalent to the flow map analysis, each translational polarity map was first rotated such that the roof of the v3V formed a horizontal line (Fig 3D, gray dashed) to correct for recording differences. The individual streams were identified for each translational polarity map by their particular direction and distance to the anterior commissure. Finally, and similar to the flow map analysis the circular statistics of each stream were calculated in a circular region (r = 100 µm) around the center of the respective stream. The average excluded cells without an identifiable TP (i.e., cells with only one cilium and cells in which the centroid of the γ-tubulin patch was closer than 3 µm to the centroid of the cell).

The above derived binarized masks were used to assess further geometric parameters. First the areas covered by the cells (β-catenin) and the cilia bundles (γ-tubulin) were simply computed by the sum of all pixels of the respective object. Second, BMA was determined as the orientation of the major axis of the ellipse shaped cilia bundle, using the MATLAB built-in regionprops.m function.

### Rotational polarity recording

Tissues stained for Odf2 and centriolin were imaged with a Zeiss LSM880 confocal laser scanning microscope equipped with a PlanApo 63x/1.4 oil DIC M27 objective (Zeiss). Excitation required 488 nm (Argon, 35 mW) and 561 nm (DPSS, 20 mW) laser lines. Individual sections of the region of interest were recorded with a 10 % overlap and automatically stitched with the Zeiss ZEN black software.

### Rotational polarity analysis

The recorded green fluorescence (centriolin) and red fluorescence (Odf2) images were individually binarized using k-means clustering (MATLAB). The outlines of the cilia bundles were calculated by combining both segmentations and subsequently applying a watershed transform to the entire image, merging close but disconnected elements into one element (i.e., one cilia bundle patch). The position of individual cilia was estimated by identifying local fluorescence peaks in the red fluorescent image (MATLAB’s findpeaks.m function applied in both x and y direction). Individual vectors were then drawn from the peak locations to the closest nearby green pixels (brighter than a selected threshold). The circular average of all vectors within one patch gives its rotational polarity vector, which is assigned with a unit length (Fig 2A). Fluorescent tracer particles that were attached to the ventricle surface are fluorescent in both channels and the cells in the particle’s vicinity were excluded from further data analysis.

### Matching rotational polarity and flow map

The RP map was manually aligned to the flow map of the same mouse explant through visual comparison using a custom-made GUI written in MATLAB. This included matching position, size and rotation of landmark structures such as a whirl or the separatrix, both of which are clearly visible in both types of data. Since the immunostaining procedure unavoidably deformed the tissue, the matching process allowed for translation, rotation, and scaling in x and y directions. Note that the matching process was always applied to the entire recorded RP map.

## Acknowledgments

We thank the MPI Multidisciplinary Sciences Imaging Core Facility and the MPI for Dynamics and Self-Organization Microscopy Facility for their support during the process of data acquisition. We also would like to thank the Animal Facility of the MPI Multidisciplinary Sciences and we are grateful to Sarah Joost and Jonas Keiler from the University of Rostock for sharing the ventricular geometry.

## Supporting information

**S1 Text. Observer-independent flow map overlap and average.** Description of the minimization procedure used to overlap and average flow maps recorded in different animals, and of the test used to quantify its accuracy.

**S1 Table. Angular difference between the direction of stream 3 and its underlying rotational polarity.** Table and colors corresponding to Fig 2E (top). RP – rotational polarity. All values in degrees.

**S2 Table. Angular difference between the direction of stream 4 and its underlying rotational polarity.** Table and colors corresponding to Fig 2E (bottom). RP – rotational polarity. All values in degrees.

**S3 Table. Angular difference between the stream directions and the underlying translational polarity.** Table corresponding to Fig 3E. ROI – region of interest, TP – translational polarity. All values in degrees.

**S1 Fig. Conservation of cell and cilia bundle size.** (A) Comparison of the cell apical area maps of four samples of adult mice. (B) Comparison of the cilia bundle area maps for the same four samples of (A). Top row is the same tissue analyzed in Figs 3C, 3D and 5B–5D. Scale bars: (A, B) 500 µm.

**S2 Fig. Conservation of the cilia bundle major axis.** (A) Comparison of the bundle major axis maps of four samples of adult mice. Top row is the same tissue analyzed in Figs 3C, 3D and 5B–5D. Scale bars: 500 µm.

